# Subcellular morphologies can generate transient receptor gradients that span the cell

**DOI:** 10.64898/2026.11.30.770265

**Authors:** Andrew C.D. Lemmex, Matthew Eichelman, Jordan Callies, Ezequiel Marron Fernandez de Velasco, Kevin M. Dean, Meghan K. Driscoll

## Abstract

Cell function is inextricably linked to cell shape and membrane architecture. This architecture spans spatial scales from global cell shape to subcellular protrusions and membrane wrinkles. Membrane morphology itself has been shown to alter the organization and signaling output of proteins associated with the membrane, in part by imposing physical constraints and altering diffusion. Here we utilize an *in silico* cell modeling platform to study the effect of diverse membrane morphologies on the distribution of the type 2 bradykinin receptor. We show that membrane protrusions are sufficient to generate transient receptor gradients on the cell surface, and that small-scale polarized membrane invaginations can induce similar gradients. Additionally, we observed that the depth of the invaginations altered the persistence of the gradient. When elongated cell shapes were combined with polarized membrane invaginations along high curvature areas, we found a complementary effect on the receptor gradient formation. We also found a similar synergistic effect when a membrane protrusion was combined with membrane invaginations in the cell membrane, with the persistence of the gradient increasing with protrusion and invagination size. Lastly, the responses we observed also held when cell shapes derived from live cell imaging were used in place of simplified shapes. Overall, these results demonstrate a role for small-scale membrane architectures in tuning the distribution of signaling components on the cell membrane, and that these small-scale structures can act synergistically with larger membrane protrusions and global cell shape.

## Introduction

Mammalian cells have varied shapes and sizes, ranging from highly branched and elongated neurons that span centimeters^1^, to round T-lymphocytes that are less than ten micrometers in diameter^2^. Cell morphology can even be highly varied within the same cell type. For example, in an epithelial-mesenchymal transition (EMT), cells shift from a squat, polarized shape attached to the basal membrane and adjacent cells, to a highly elongated shape with greater migratory capabilities^3^. Indeed, mesenchymal cells can then undergo further changes through a mesenchymal-amoeboid transition (MAT), which is characterized by cell rounding and reduced adhesions^4^. In addition to modulating their overall morphology, cells use a variety of subcellular membrane protrusions to interact with and navigate within their environment. For example, cells can extend flat, sheet-like protrusions termed lamellipodia^5^, hemi-spherical protrusions termed blebs^6^, or finger-like filipodia and microvilli. These protrusions are typically a few micrometers in scale, yet cells also structure their morphology at even smaller scales. Membrane invaginations are plasma membrane wrinkles and infolds with sizes ranging from 50 to 100 nm^7^. These invaginations are involved in numerous cell processes, and are thought to play a critical role in acting as membrane reservoirs to store excess membrane to support the extension of cell protrusions^8^.

Given the relationship between cell morphology and function, there is great interest in understanding the role that morphology plays in influencing and organizing specific molecular and signaling components within the cell. Previous work by Rangamani et al.^9^ used computational simulations and experiments to demonstrate that elongation of cell shape can drive the formation of transient receptor gradients as a consequence of the varied local surface area-to-volume ratio (SA/V) of elongated cells. The surface-to-volume ratio is the ratio of plasma membrane surface area to the cytoplasmic volume contained within that membrane. For reactions with both membrane bound and cytoplasmic components, such as receptor signaling, greater membrane surface area provides a greater relative abundance of membrane-bound components per cytoplasmic volume. Functionally, the local SA/V then acts as a dial to tune the degree to which a process is limited by membrane or cytosolic diffusion. The local SA/V varies with cell curvature, so this tuning can result in the curvature dependent formation of signaling microdomains.

Cells can directly leverage changes in SA/V created by altering membrane morphology to carry out specific processes. For example, filopodia, which are long finger-like cell protrusions^10^, have a high SA/V ratio due to their cylindrical shape. As a consequence, they have been shown to be exquisite sensors of their surrounding environment, with few signaling molecules needed to achieve a high local signal concentration^10–14^. However, the degree to which components in a signaling pathway may be generically influenced by small-scale membrane curvatures is an underexplored area. Cell morphology is highly dynamic and complex at both global and small cell scales while also being tightly connected to cell signaling and behavior. This creates significant challenges when attempting to dissect out specific effects that cell geometry plays in cellular signaling without also perturbing other cell processes and creating confounding effects. Theoretical modeling can overcome these issues to specifically isolate cell morphology, avoiding confounding effects from the alteration of signaling and cellular processes in biological systems.

Here we utilize the cell modeling software VCell to model the effect of varied membrane morphologies on the distribution of the Bradykinin G-protein Coupled Receptor (GPCR), a signaling pathway previously studied by Rangamani et al. Biologically, the B_2_R pathway is predominantly a regulator of the cardiovascular system, with its dysregulation leading to diseases such as hypertension^15^. Our simulations demonstrate that the presence of polarized protrusions is sufficient to induce transient gradients of the Bradykinin GPCR that span the cell. Likewise, polarized membrane invaginations, such as those that occur at the base of protrusions, can also induce similar transient gradients. When the concentrations of arrestin-bound Bradykinin GPCR were simulated using shallow vs deep invaginations, we found that deeper invaginations led to greater persistence of the transient gradient. When cell elongation was incorporated into simulations alongside polarized membrane invaginations, we observed a synergistic effect when invaginations were placed along areas of higher membrane curvature as the cell was elongated. This effect was inverted when invaginations were placed away from the curved membrane. Given the coupling of morphology across scales, we also modeled the effect of a single protrusion on a cell that was otherwise homogenously covered by membrane invaginations. We found that the presence of even a single protrusion was capable of generating a gradient and that increasing protrusion size and invagination depth worked synergistically to increase the duration of the gradient. Lastly, we demonstrated that these results held when cell shapes derived from live cells were used as an input to the model. These results suggest that the polarization of varied cell membrane structures ranging from the nanometer to micrometer scale could modulate the dynamics of signaling pathways associated with the cell membrane.

## Results

### MV3 melanoma cells have dynamic convoluted surface curvature

In living biological systems, membrane curvature and cell dynamics bridges multiple scales. To demonstrate this, we imaged a morphologically dynamic MV3 melanoma cell line expressing a fluorescent membrane label with a laser scanning confocal system equipped with an NSPARC detector. This super-resolution system has an approximate lateral resolution of up to 100 nm and axial resolution of 300nm. Cells displayed a variety of protrusions, and were highly decorated with bleb-like membrane protrusions (Fig 1A). Quantification of the membrane curvature showed a continuous distribution of mean curvatures ranging from -1 to 2 µm^-1^ (Fig 1B). The curvature peak near 0 µm^-1^ is likely the result of the cell sitting on a flat surface. However, while larger membrane structures were easily imaged and could be quantified, smaller scale structures such as invaginations appeared to be below the resolution limit of even this super-resolution microscope. Observing a single image slice from the z-stack of the MV3 cell reveals apparently highly convoluted membrane invaginations (Fig 1C&D, arrows in inset). These are likely areas of membrane invagination with high curvature and structure, which are below the resolution of the imaging system and thus appear as areas of high membrane signal with indistinct structure. This is consistent with previous work investigating various invaginated membrane structures that places their dimensions in the 50 nm to 150 nm range^16–18^, below the diffraction limit of standard microscopy systems. These cells thus simultaneously exhibit curvatures ranging from approximately 0.1 µm^-1^, corresponding to the overall cell elongation, to at least 10 µm^-1^, the scale of membrane invaginations. Membranes typically rupture near 100 µm^-1^, so curvatures higher than this would seem unlikely^19^.

**Figure 1.**
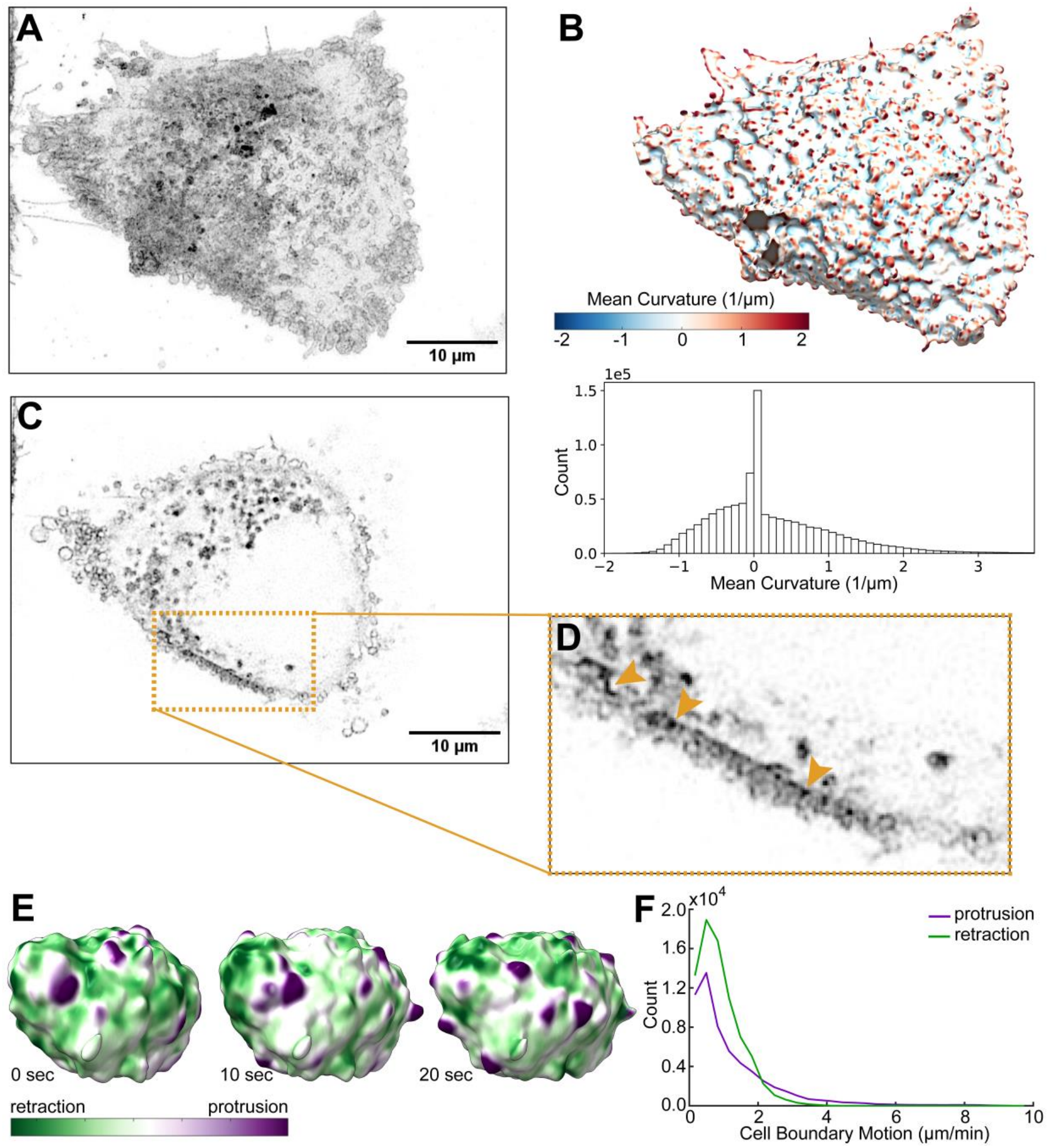
Melanoma cells have highly dynamic membrane morphology and curvature. A) Maximum z-projection of an MV3 melanoma cell expressing an mCherry-CAAX membrane label. B) 3D-mesh generated from the cell in panel A and colored according to calculated mean surface curvature. A histogram of the curvature is below. C) A single slice taken from the z-stack used to generate the projection in A. D) Zoomed in view of C with arrows pointing to areas of high membrane signal. E) Calculated surface motion of an MV3 melanoma cell embedded in collagen. F) Velocity of protrusive and retractive motion measured from the cell shown in E from 0 to 10 seconds.

Since signaling gradients created from cell morphology were previously found to be transient, we next sought to measure how quickly cell morphology itself changes. We performed timelapse imaging of the MV3 cell line embedded in a 3D-collagen matrix using a custom-built axially-swept light sheet microscope, capturing the 3D volume of the cell every 10 seconds. We then measured the surface motion using u-Shape3D. Our results show regions of highly protrusive membrane, which appear to overlap with morphological protrusions, embedded within the otherwise largely retractive cell surface (Fig 1E). A motion histogram of the cell shown in 1E, corresponding to movement from 0 to 10 seconds, confirms that protrusions tend to have slightly greater magnitudes than retractions (Fig 1F). The surface speeds measured, which range from 0 to 5 µm/min, as well as the images themselves, suggest that at the scale of individual protrusions cell morphology is highly dynamic, with protrusions extending or retracting within 10 seconds. This protrusive timescale is consistent with previous work investigating protrusions in different systems^20–22^. To better understand how membrane structures across scales influence cell surface proteins, we next turned to *in silico* modeling.

### Bradykinin 2 receptor pathway modeling demonstrates that cell polarization can induce signaling gradients

Given the previous work demonstrating the role high membrane curvature plays in localization of signaling components, and the high membrane curvature inherent to membrane protrusions and invaginations, we reasoned that such structures may play a similar role in increasing receptor localization as increasing cell ellipticity. To explore this, we utilized the modeling software VCell and the Bradykinin receptor pathway (B_2_R) originally simulated by Rangamani et al. Upon binding with its ligand, the receptor is phosphorylated by G-protein receptor kinase (GRK). Following phosphorylation, the Bradykinin receptor is rapidly bound by β-arrestin and then internalized (Fig 2A). We first recapitulated the Bradykinin receptor distribution shown by Rangamani et al. that occurs in response to high cell ellipticity, which is characterized by higher receptor concentration (molecules/µm^2^) at the vertices of the ellipse (Fig 2B). This transient effect, occurring over the course of 60 seconds, was experimentally validated by Rangamani et al. in cells using nanopatterned surfaces^9^.

**Figure 2.**
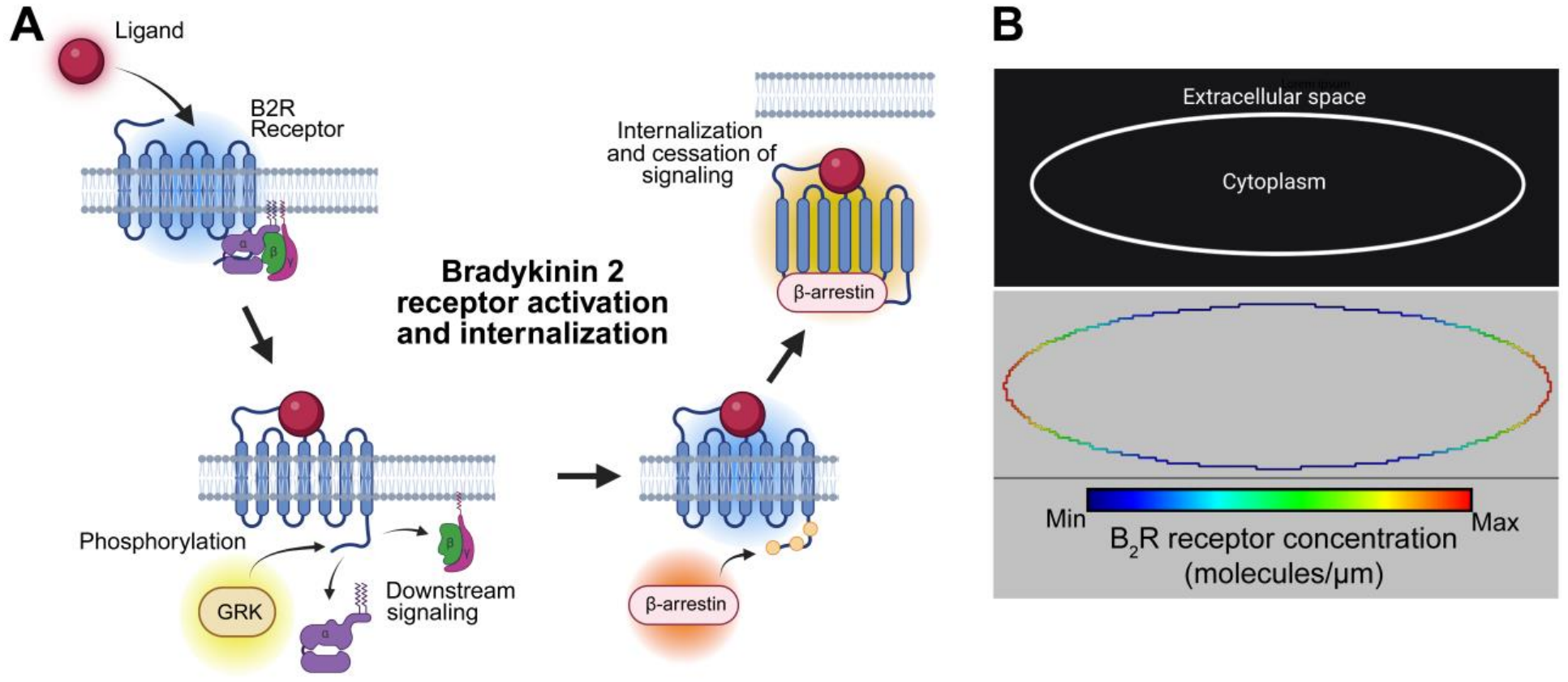
Simulating the effect of cell ellipticity on the plasma membrane distribution off type 2 Bradykinin receptor. A) Cartoon schematic of the components of the Bradykinin 2 receptor pathway modeled in simulations. B) Recreation of Ragnamani et al. results demonstrating that an elliptical membrane shape results in localization of the B2R receptor to highly curved membrane surfaces.

### Polarized membrane protrusions induce transient receptor gradients in the cell membrane that span the cell

Like cell ellipticity, membrane protrusions also locally change curvature, so we next modeled Bradykinin receptor signaling on protrusive cell geometries. In particular, we modeled cell blebs, a type of protrusion that many cells, including the MV3 cells in Figure 1, tend to extend. Cell blebs are round protrusions that occur when the membrane detaches from the actin cortex and can grow to 1-10 µm in diameter. Since they exhibit less extreme curvatures than other protrusion types, we expect them to have a reduced effect on signaling compared to other protrusions. The morphologies imaged in Figure 1 show that membrane blebs can exist either as a singular protrusion spatially distinct from others in the area, or contiguous with other neighboring protrusions. To evaluate the effect that the number of protrusions has, as well as the effect of the spatial distribution of those protrusions relative to each other has, we generated several cells with differing number of protrusions either non-overlapping or overlapping (Fig 3A) and modeled the effect on B_2_R receptor localization and concentration. In all cases B_2_R concentrations were increased within the protrusions relative to the non-protrusive membrane. Simulations run for 60 seconds showed that receptor concentrations peaked around 10 seconds before decreasing over the remaining duration of the simulation. Interestingly, non-overlapping protrusions demonstrated a notably higher peak in B_2_R concentration and a much slower decrease in post-peak concentration over time (Fig 3B). Overlapping protrusions showed a similar decrease in concentration over time, with additional overlapping protrusions leading to slightly lower peak receptor concentrations (Fig 3B). These results show that protrusions can generate transient gradients of cell surface receptors, with the specific protrusive structure altering the temporal dynamics of the gradient.

**Figure 3.**
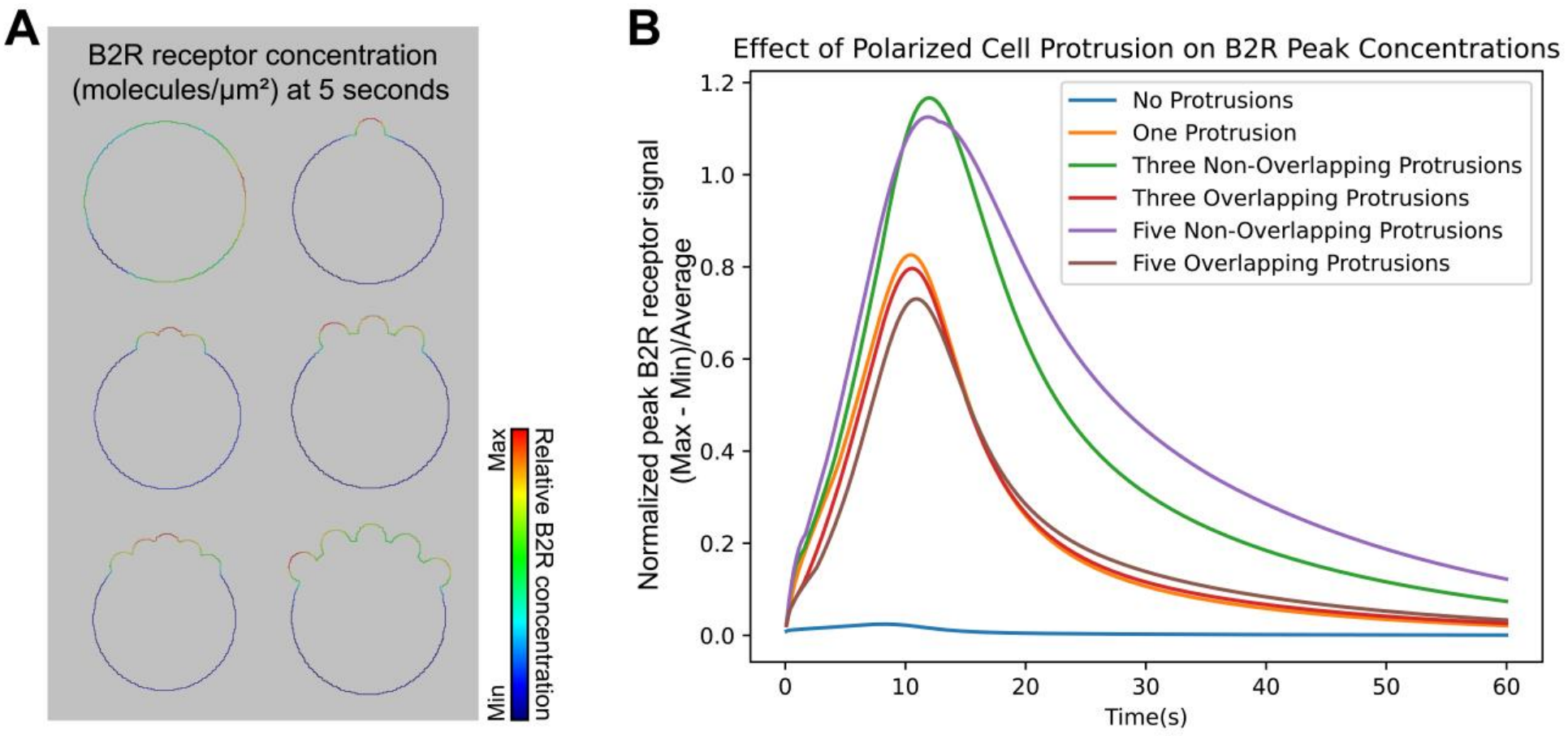
Cell protrusion number and spatial distribution strongly modulates the peak B_2_R localization and concentration. A) Cell shapes with varying protrusions, colored by relative B_2_R concentration at 5 seconds. B) Peak B_2_R receptor concentration, normalized by average concentration, across the cell over a 60-second simulation.

### Polarized membrane invaginations can also induce signaling gradients that span the cell

Next, we generated a variety of cell shapes with invaginations, a membrane structure even smaller than protrusions. We assessed the impact of polarized invaginations on the concentration of β-arrestin-bound B_2_R both within the invagination itself, as well as across the cell. We reasoned that evaluating the β-arrestin-bound receptor would give us insight into the overall response and behavior of the signaling pathway, as the arrestin bound form is the final step following initial receptor-ligand binding in the modeled pathway. To assess concentrations within the invagination, two points were chosen, one at the tip of the invagination and one at the base of the invagination (Fig 4A, blue circles). To evaluate the diff erence in concentration across the cell one point was selected within the invagination and another point was selected opposite the invagination on the membrane surface (Fig 4A, orange circles). Additionally, we also varied the depth of invagination, finding that deep invaginations led to the formation of a higher and sharper concentration of arrestin-bound receptor within the invagination over time compared to shallow invaginations (Fig 4B) when qualitatively assessed. Within the context of shallow invaginations simulated over 10 seconds, we found that concentrations within the invagination developed a sharp gradient initially that decayed and approached equilibrium over the course of ten seconds, while the relative difference across the membrane sharply increased and then plateaued over the same time (Fig 4C). We extended the simulation to sixty seconds and found that the difference within the invagination continued to decay and reached a final apparent equilibrium at around 20 seconds. In the extended simulation we found that the time for the relative difference across the cell to reach its equilibrium was quite delayed, occurring between 50 and 60 seconds (Fig 4C). When simulations were run with deep invaginations, we found that the decay of the concentration to equilibrium was similar in terms of timescale to the shallow invaginations, though the plateau for the difference across the membrane settled higher with deep invaginations suggesting the maintenance of a relatively larger gradient in the cell (Fig 4D). Additionally, the gradient difference within the invagination was much higher initially than what we observed in the shallow invaginations (Fig 4D) though it decayed to a similar plateau. These results demonstrate that membrane invaginations directly alter the distribution and dynamics of the β-arrestin-bound B_2_R, and that the morphology of the invagination (shallow vs deep) has a further tuning effect on the equilibrium dynamics.

**Figure 4.**
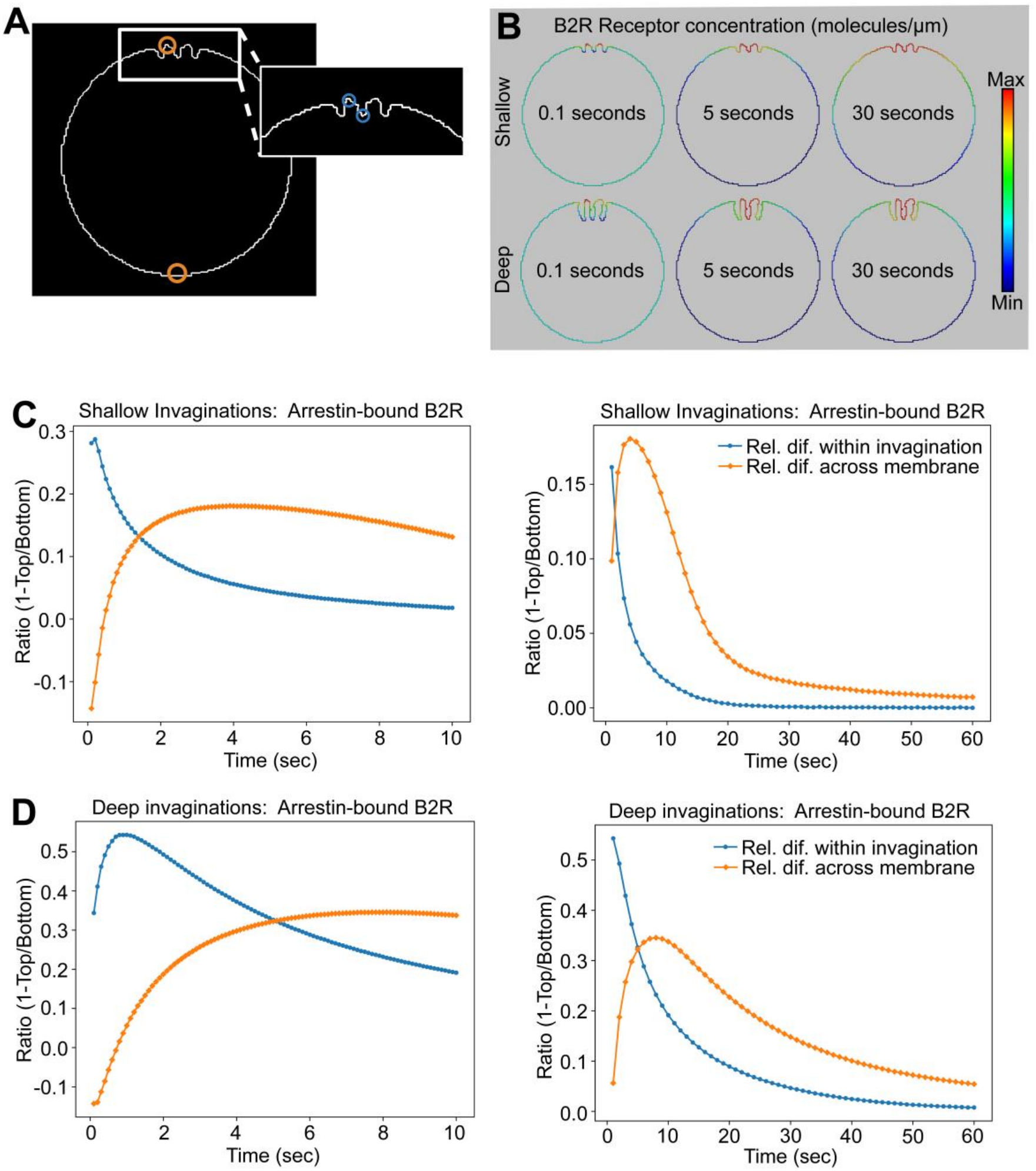
Bradykinin 2 receptor forms high concentrations within invaginations compared to non-invaginated surfaces. A) Example of analyzed cell shape with shallow invaginations. Orange and blue circles represent points chosen for comparing B2R receptor concentrations either across the cell or within invaginations respectively. The relative differences in concentration were calculated as 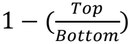. B) Examples of B2R membrane concentration in cells with shallow or deep invaginations, showing B2R localization over 30 seconds. C) Results of 10 and 60 second simulations, measured every 0.1 and 1 second respectively, comparing the development of arrestin-bound B2R concentrations within shallow invaginations or comparing concentrations in the invagination compared to the cell membrane. D) Same as in C except the cell was simulated with deep invaginations.

### Invaginations that polarize in concert with cell elongation amplify induced signaling gradients

Next, we wanted to investigate how cell ellipticity could interact with the presence of membrane invaginations to influence the receptor localization and concentration on the cell membrane. We generated cell shapes with increasing degrees of ellipticity, as well as with invaginations either on the top or side of the cell shape (Fig 5A and 5B). When visualizing the concentration of the B_2_R receptor at 5 seconds we observed increasing concentrations along the higher curved area of the ellipse, as expected and previously reported. When invaginations were included on top of the cell we found this created a third “pole” of high B_2_R concentration. Invaginations placed within the higher curved membrane of the ellipse resulted in an area of higher B_2_R concentration compared to when invaginations were either not present or located on the top of the cell (Fig 5C). To assess the effect of the invaginations and ellipticity over time, the maximum spike in concentration was calculated for each time point by taking the difference between the maximum and minimum B_2_R concentration and dividing it by the average B_2_R concentration of the cell at that timepoint. In all cases the inclusion of invaginations on the membrane resulted in a large spike in the B_2_R signal between 10 and 15 seconds, with differences in the magnitude of signal depending on if invaginations are located on the top or side of the cell. This spike was also observed as ellipticity was increased (Fig 5D). Invaginations consistently located on the side resulted in the highest peak magnitude, while invaginations on the top in the highest degree of ellipticity had the least (Fig 5D).

**Figure 5.**
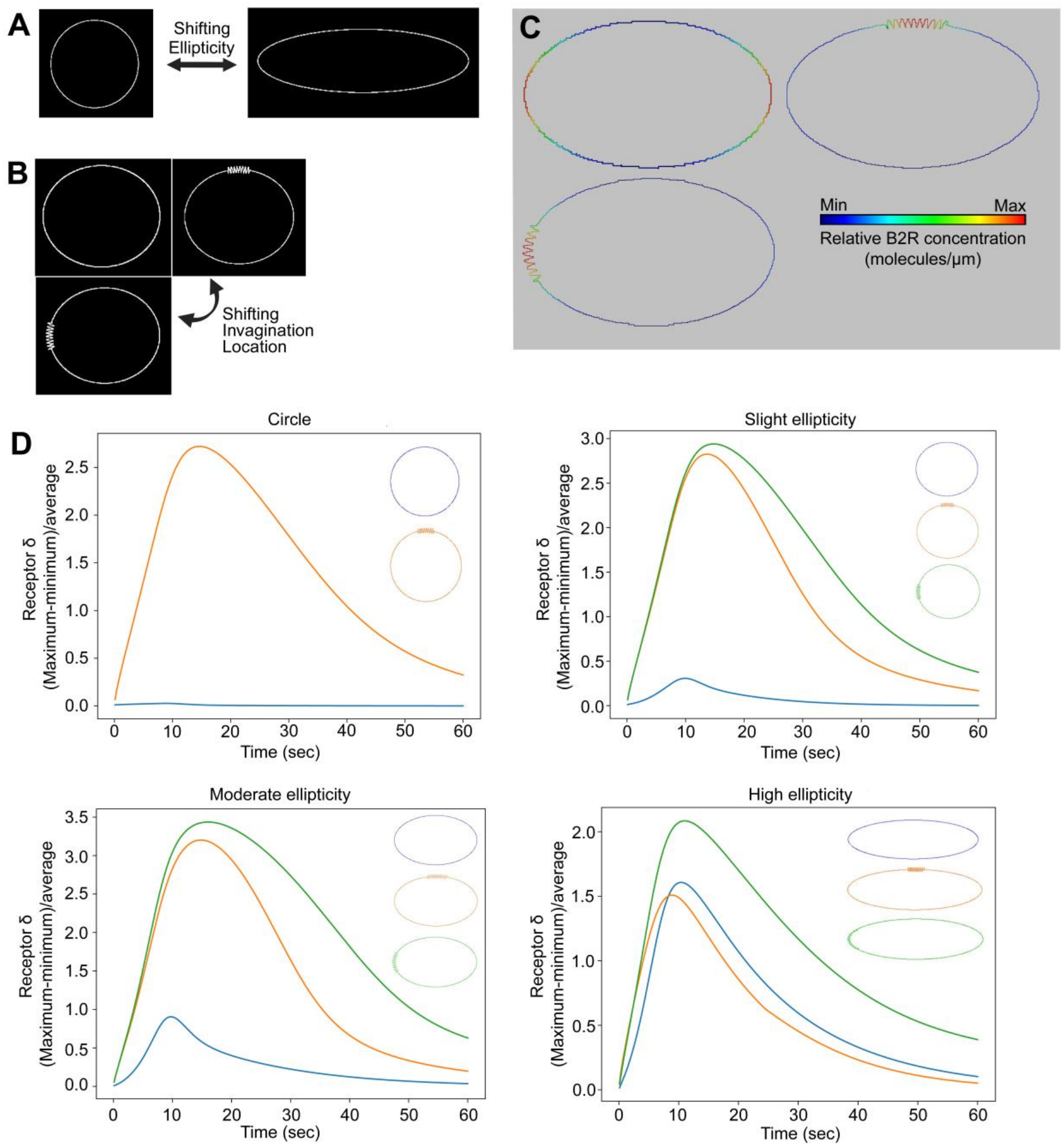
B2R concentrations formed via invaginations can enhance or compete with concentrations formed via elliptical cell shape. A) Example change in cell shape ellipticity used in simulations. B) Addition of invaginations either on the top or side of shapes used in simulations. C) Elliptical cell shape with either no invaginations, invaginations on top or invaginations on the side colored by B2R surface concentration at 5 seconds. D) Cell shapes with increasing ellipticity either lacking invaginations or with invaginations on the top or side. The difference between the maximum and minimum B2R concentration normalized to the average concentration is plotted on each graph.

This suggests a synergistic effect between the invaginations and the higher areas of membrane curvature at the ends of elliptical shapes. Additionally, the gradient created by polarized invaginations alone is much larger than that from just increasing cell ellipticity, suggesting that invaginations, or other subcellular morphologies, could play a potent role in shaping signaling (Fig 5D).

### Protrusions that locally unfold invaginations can create signaling gradients even in the absence of invagination polarization

In a cell context, membrane invaginations act as membrane reservoirs that support dynamic membrane remodeling such as protrusion formation^8,18,23^. For example, membrane blebs directly unfold invaginations during their initial formation^24,25^. Given the apparent interaction between global cell curvature (ellipticity) and membrane invaginations, as well as the biological connection between protrusions and invaginations, we extended our simulations to explore the potential interaction between invaginations and blebs in forming signaling gradients. We simulated cell shape with increasing invagination depth, increasing bleb size, or both (Fig 6A), and then assessed how long it took for the maximum and minimum concentrations of arrestin-bound receptor to reach 5% of each other, i.e. reach an equilibrium. We found that increasing both invagination depth and bleb size resulted in a significantly longer time for the arrestin-bound B_2_R gradient to decay and reach equilibrium (Fig 6B). Increasing invagination depth from 0.02 to 0.06, a dimensionless coefficient used to define the invaginations, was also sufficient to begin increasing the gradient decay time, though to a much lesser extent than increasing bleb size and invagination depth concurrently.

**Figure 6.**
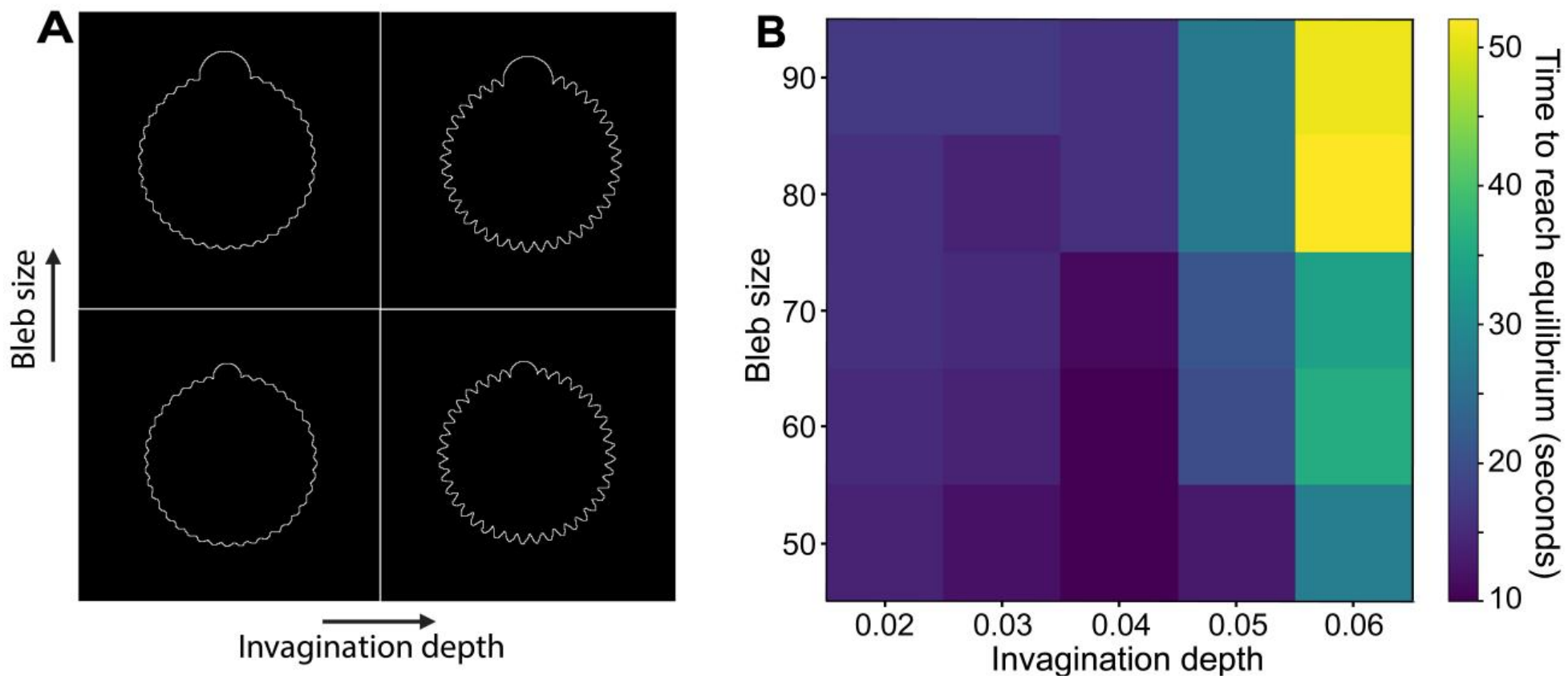
Arrestin bound B2R concentration shows slower dynamics with increasing invagination and bleb size. A) Examples illustrating the increased bleb size, invagination depth, or both, used in simulations. B) Heat map of increasing invagination depth vs bleb size with gradient decay measured by the number of seconds lapsed for the minimum and maximum concentrations of the arrestin-bound receptor to reach within 5% of each other.

### Cell shapes derived from live-cell imaging shows similar Bradykinin receptor responses in simulations as simplified cell shapes

Given the membrane morphological complexity that exists in living systems, we wanted to evaluate how a cell shape derived from a live cell might respond when used in VCell simulations, and whether results were consistent with the simplified cell shapes. MV3 cells were embedded in a 3D collagen matrix and imaged utilizing an axially-swept light sheet microscope. Imaging data was used to generate a 3D mesh of the cell and curvature of the cell surface was calculated (Fig 7A). A slice from the image Z-stack was selected and hand traced to generate an outline of the cell shape (Fig 7B). Hand tracing was used rather than automated image segmentation to preserve as many membrane invaginations as possible. The cell outline was then utilized as the geometry for a VCell simulation. Areas of higher curvature appeared to act as nodes of higher B_2_R concentration while flatter areas of the shape developed lower concentrations of the receptor, consistent with our previous simulations (Fig 7C). Interestingly, two nodes of high B2R concentration within areas of higher membrane curvature developed within 5 seconds that persisted throughout the 60 second simulation (Fig 7C). Flatter areas of the cell outline also had a persistently lower concentration of the B_2_R receptor (Fig 7C). As before, we calculated the average normalized difference between the maximum and minimum concentration of pathway components at each time-step of the simulation. B_2_R had a characteristic spike in signal, with the highest concentration occurring roughly 13 seconds into the simulation before slowly decreasing and approaching a plateau (Fig 7D). Notably, phosphorylated B_2_R and arrestin-bound B_2_R quickly reached their concentration peaks in the first 3 seconds, before decreasing and approaching their plateau after 30 seconds (Fig 7D). Using shapes reflective of real cell morphologies, we observed similar localization and equilibrium dynamics that arose from our simulations with simplified cell shape.

**Figure 7.**
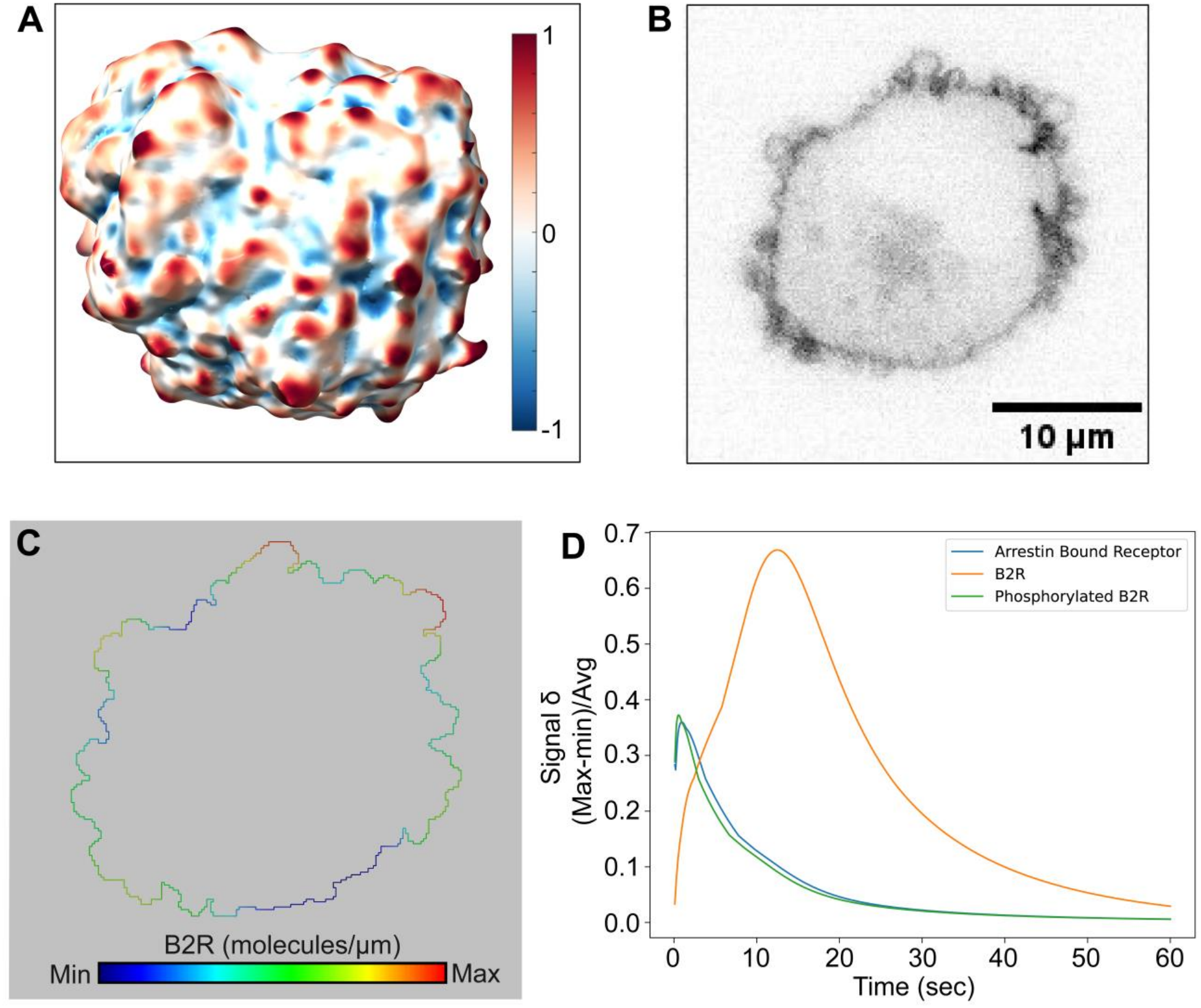
Cell shapes obtained from live cell imaging demonstrate similar B2R receptor signaling component localization as simulations with simplified shapes. A) An MV3 melanoma cell embedded in collagen colored by membrane curvature. B) Slice of an MV3 melanoma cell taken from a z-stack used to generate the mesh shown in A. C) Hand drawn outline of the slice shown in B, colored by simulated B2R receptor concentration at 5 seconds. D) 60 second simulation of components in the B2R signaling pathway using the cell shape shown in C.

## Discussion

To investigate the possible influence of membrane invaginations and protrusions in shaping the distribution of cell surface proteins, we utilized *in silico* simulations combining cell shape and membrane morphology with components of the Bradykinin 2 receptor pathway. Previous work has shown that membrane protrusions, such as filopodia, exploit changes in the membrane SA/V ratio to carry out specific functions^10–14^. Here we show that membrane invaginations act in concert with global cell shape to alter the localization of the B_2_R receptor through alterations in the SA/V. Of particular note is the transient nature of the effect, with invaginations promoting an initial spike of receptor concentration that slowly equilibrates over time. These invaginations also work in concert with large membrane protrusions to tune receptor concentration and time to reach equilibrium. This effect is not reliant on intrinsic cell processes or curvature-sensing by the receptor, suggesting that this could be a general mechanism present in cell systems. Alternatively, cells may need to actively counteract this effect in order to stabilize certain protein distributions. In either case, the observed timescales of peak receptor concentration occurring within 10 to 15 seconds followed by decay to equilibrium in 60 seconds matches experimentally observed life-times of bleb-based protrusions^6,21,26^. This places our simulation results within a timeframe consistent with other cellular protrusive processes.

The work presented here supports membrane curvature acting as an organizer of membrane proteins through physical constraints. However, our simulations did not incorporate dynamic membrane restructuring or feedback loops between signaling components and morphology, i.e. direct curvature sensing. Cells are not simply passive recipients of curvature, they sense, adapt and induce curvature to carry out cell functions^27^. As such, future work should focus on incorporation of curvature sensitive components within the model. Additionally, building models that integrate dynamic membrane structures will be critical to understanding curvature sensitive feedback loops. These modeling efforts should be paired with imaging experiments to fully elucidate the role membrane invaginations play as a mechanism of organization for proteins on the cell surface. Overall, cells are highly dynamic and navigate complex 3D environments by altering their geometry. Understanding the cross-talk between cell geometry and protein organization on the membrane is crucial to grasp how cells accurately organize their own functions and processes.

## Methods

### Cell culture

MV3 melanoma cell lines were cultured at 37°C and 5% CO_2_ in Dulbecco’s Modified Eagle Medium with high glucose (Gibco Cat# 11960044). Media was supplemented with HEPES, 1mM sodium pyruvate, 1mM L-alanyl-L-glutamine supplement (Gibco GlutaMAX (35050061)), 10% heat-inactivated Fetal-Bovine Serum (Gibco, A5670801) and a 1x penicillin, streptomycin, and amphotericin B solution (Gibco 15240062). For confocal imaging, 1000 to 2000 cells were seeded 24 hours before imaging on ibidi 8-well chamber slides (cat# 80826). Immediately prior to imaging, cells were gently washed with Fluorobrite medium (Gibco, cat# A1896701) supplemented with 10% FBS, 2mM Sodium Pyruvate, 2mM L-alanyl-L-glutamine supplement (Gibco GlutaMAX (35050061)) and a 1x penicillin, streptomycin, and amphotericin B solution (Gibco 15240062). In order to avoid disturbing the cells when washing, 100uL of media was removed from the well (from a total of 200uL), and then 200uL of fresh fluoborite was added. This was repeated 4 to 5 times to wash out the DMEM without disturbing cell adherence.

### Preparation of collagen embedded cells

For preparing collagen embedded cells, we used type I bovine collagen at a stock concentration of 3mg/mL (Advanced Biomatrix 5005). A 1mg/mL collagen solution was prepared by mixing 100 µL 10x PBS, 250 µL ddH2O, 10 µL 1M NaOH. This solution was mixed well and 700 µL of collagen was added and gently pipetted until well mixed. In parallel, cells (cultured in a 10 cm dish) were prepared by washing with 5 mL of DPBS followed aspiration and addition of 1mL of 1x TrypLE select enzyme (Gibco 12563011). Cells were then incubated at 37°C and 5% CO_2_ until they detached. 9 mL of cell media was then added to neutralize the TrypLE and transferred to a 15 mL falcon tube. Cells were then counted to determine total number of cells before pelleting by centrifuging for 5 minutes at 300 x g. Following this, media was aspirated from the cells and the cells were resuspended using DMEM such that the concentration of cells was between 2.5 and 5 million cells per mL. 200 µL of this resuspension was then added to the prepared collagen. The cell+collagen mix was gentle pipetted to homogenously distribute the cells. 100 µL of cell+collagen suspension was then pipetted into a custom sample holder for use with the ASLM. The prepared sample was incubated at 37°C and 5% CO_2_ for 30 minutes. Samples could either be imaged the same day after the collagen fully polymerized, or placed in a dish filled with media to cover the sample and incubated overnight, then imaged the next day.

### Cloning and stable line generation

The lentiviral mCherry-CAAX plasmid was a gift from Minna-Roh Johnson (University of Utah). The pLenti plasmid was used to generate lentivirus for MV3 cell transduction. Viral particles containing the mCherry-CAAX transgene of interest were generated by transfecting HEK293T cells with the 2nd lentiviral system to produce non-replication competent lentivirus particles. Conditioned media containing the viral particles was collected and processed, and then utilized to transduce wildtype MV3 cells. 72 hours post-infection MV3 cells were collected and put under 3 µg/mL puromycin selection for 3 to 4 weeks before use in experiments.

### Imaging

For confocal imaging related to figure 1, a Nikon AX R laser scanning confocal system equipped with NSPARC was utilized with a 100x oil immersion objective. Additionally, a stage-top incubator set to 37°C and 5% CO_2_ was used. Samples were excited with a 594 nm laser line and collected emission was set to 607 – 850 nm. Images were deconvolved using NIS Elements software with ‘automatic’ settings. Figure 6 utilized a custom-built axially-swept light sheet microscope with a 488 nm laser line for excitation and emission filters collecting at 525nm.Details of the light sheet are outlined in Dean et al. 2022^28^. For light-sheet imaging, MV3-GFP-KRAS^G12V^ cells were embedded in collagen as described above and carried out previously^29^. The cell-collagen mixture was pipetted into a custom sample holder and allowed to polymerize at 37°C and 5% CO_2_ for one hour prior to imaging. Whole cell volumes were collected with 150 to 300 z-slices, depending on cell size, at a step size of 0.2 micrometers.

### Image analysis

Images were analyzed and membrane curvature calculated using u-Shape3D as described previously^29,30^. In short, the TIF file of the acquired z-stack was first deconvolved using a previously acquired PSF via six iterations of the Richardson-Lucy algorithm. The deconvolved image was then thresholded, surface features were extracted and a triangle mesh of the cell surface was generated. The membrane curvature was measured using the cell mesh as previously described. The triangle mesh was exported as a DAE file, and was imported into ChimeraX^31,32^ to make the final rendering used in the figure. Matlab was used to generate histograms of the curvature. u-Shape3D settings were kept at default except for the following: apodization height was set to 0.03, inside dilate and erode were set to 6 and 6.5 respectively, smoothimagesize was set to 0.4 and image gamma was set to 0.7.

### Virtual Cell numerical simulations

All VCell^33,34^ simulations, referred to as Biological Models or BioModels, are divided into physiology and application sections. Physiology defines the signaling pathway to be modeled and the spatial relationships. The application section contains the specific cell shape and mapping of signaling components as well as biochemical information such as molecule concentrations and rates of diffusion. In this work, applications were deterministic explicit network models in 2D space. Geometries were defined as a 10 by 10 by 0 μm domain with a mesh size set between 200, 200, 1 and 389, 389, 1. Using a smaller or larger mesh has trade-offs amongst accuracy, size, and speed. As such, we did not use a mesh larger than 389, 389, 1 (the size of the imported cell images). Cell geometries were either imported as files or constructed analytically. The initial conditions and diffusion constants of the species defined in BioModel physiology were varied or taken from experimental data on specific reaction kinetics. Simulations were run with 0.1 second time steps and the fully implicit finite volume solver.

### Generating invaginated membrane images

The cell geometry images that we imported into VCell were first created utilizing a python script to draw a circle with a user specified radius. To generate invaginations a used defined section of the circle was replaced with invaginations drawn by a modified sine wave for reproducibility between shapes. For elliptical shapes the same strategy was used with the user inputting a specific ellipticity parameter increase or decrease the degree of ellipticity. Following this, cell shapes were exported as JPGs and then imported into Fiji for conversion to 8-bit. Following this, images were then converted to binary and saved. The binary image was then imported into VCell. Using a binarized image simplified the automated thresholding step that VCell carries out when defining domains. In some cases, the mesh size of the image prevented the proper closing of membrane segments. In these situations, membrane segments were connected by hand in VCell.

## Acknowledgements

This work was supported by the National Institutes of Health (5R35GM155310, T32GM156572 and RM1GM14539). The Virtual Cell is supported by NIH Grant R24 GM137787 from the National Institute for General Medical Sciences. This work was supported in part by the resources and staff, through image acquisition and analysis, at the University of Minnesota University Imaging Centers (UIC) SCR_020997. Molecular graphics and analyses performed with UCSF ChimeraX, developed by the Resource for Biocomputing, Visualization, and Informatics at the University of California, San Francisco.

## Notes

### Competing Interest Statement

K.M.D. is a founder of Discovery Imaging Systems, LLC, is an inventor on a patent related to ASLM, and has a consulting agreement with 3i, Inc. (Denver, CO, USA).

